# Semi-automated phenotyping of the gastropod shell from the geometry of the conchospiral

**DOI:** 10.64898/2026.12.04.771344

**Authors:** Sylvain Gerber, Isabelle Allexandre, Paul Zaharias

## Abstract

We describe a protocol for the semi-automated phenotyping of gastropod shells. From a 3D model of a shell reconstructed from computed tomography (CT) data, the digitized spiral suture allows placing the model in standard orientation based on the differential geometric properties of the conchospiral. Within this standard reference frame, virtual shell sections containing the coiling axis are obtained and the inner and outer surface outlines of the shell are automatically landmarked at high-density using a radius-based neighborhood search applied to a specified subset of the mesh vertices. Configurations of landmarks and semi-landmarks can then be processed with the tools of geometric morphometrics to provide detailed, longitudinal information on size and shape ontogenetic variation. While the overall approach rests on the geometry of the conchospiral, it is shown to be robust to allometric variation in the rates of shell expansion and translation, as well as to the presence of ornamentation and lateral shell ‘compression’. The protocol is therefore applicable, in principle, to a broad range of gastropod and other mollusc shell shapes.

## 1 Introduction

Recent years have seen major advances in imaging techniques and computational approaches that greatly facilitate, or even automate, the acquisition of phenotypic data, thereby contributing to the development of phenomics (Houle et al., 2010). In morphometrics, these advances have given rise to high-density morphometrics, an “intensive phenotyping” approach in which the size and shape of a morphological structure are captured using large sets of landmarks and semi-landmarks (e.g., Bardua et al., 2019; Goswami et al., 2019). The appeal of dense landmarking schemes lies in their ability to provide broader coverage of the structure of interest and reveal subtle morphological variations. However, the morphometric characterization of some organisms remains challenging, particularly when their morphology does not readily lend itself to conventional morphometric approaches.

While the molluscan shell played a seminal role in establishing the notion of morphospace that is central to morphometrics (Gerber, 2026; McGhee, 1999; Raup, 1966), the quantitative description of shell morphology has proved difficult, giving rise to a large and diverse array of approaches, with varying degrees of success. Morphologists have traditionally treated the descriptions of coiling pattern and ornamentation separately, since these two features are difficult to accommodate within a single morphometric framework. The shell itself, as an accretionary structure laid out by the temporal secretion of calcium carbonate at the apertural margin, is a record of the successive relative positions of the peristome. The shape of the peristome, however, is often not conducive to the identification of homologous morphological landmarks. As a consequence, landmark-based morphometric analyses (including those using landmarks to define particular linear measurements) require some form of standardization of the orientation of the shell in order to define extremal landmarks and ensure reproducible data acquisition. Before the advent of modern imaging techniques, shell morphometrics often relied on polished sections of carefully oriented specimens cut along planes containing the coiling axis (e.g., Raup, 1966; Schindel, 1990). In recent 2D morphometric studies, the positioning of landmarks remains conditional upon a standardized shell orientation (e.g., Doyle et al., 2018; Larsson et al., 2020). In both cases, shell orientation is visually determined by the operator, either during the grinding process or during photographic acquisition.^1^

The present paper has two objectives. Given a 3D model of a gastropod shell reconstructed from computed tomography (CT): (i) we describe a protocol for positioning the 3D model in standardized orientation, based on the geometric properties of the digitized shell suture. This allows the definition of optimal, virtual section planes containing the coiling axis (i.e., axial sections) at any position along the digitized suture. (ii) we describe an automatic, high-density 2D landmarking approach for capturing the shape of the inner and outer shell-surface outlines from a predefined number of sections. We first present the mathematical derivation of the standardized orientation, then detail the computational aspects of its implementation, and finally demonstrate its application through examples of morphological analyses.

## 2 Gastropod shell geometry and the conchospiral

### 2.1 Informal description

The 3D shell models reconstructed from CT scan data are generally in arbitrary poses, with the coordinates of their mesh vertices (stored in STL files) expressed in arbitrary coordinate systems. Many shells exhibit a geometry that evokes that of a conical spiral, or conchospiral. The suture, formed by the contact between successive whorls, is an example of a curve that approximately follows this geometry. When a conchospiral is oriented so that its coiling axis coincides with the *z*-axis of a Cartesian coordinate system, its unit tangent vectors have a characteristic pattern: their *z*-components are constant and, in the *xy*-plane, pairs of points lying on opposite rays from the center of the logarithmic spiral have antiparallel tangent vectors. These geometric properties of the digitized suture can therefore be used to determine the optimal rotation and translation needed to reorient a shell model in a convenient Cartesian coordinate system for subsequent morphometric data acquisition.

### 2.2 Mathematical derivation

We work in Euclidean space, identified with ℝ^3^, equipped with the standard Cartesian coordinate system (*O*, **e**_*x*_, **e**_*y*_, **e**_*z*_) and the standard inner product. Abstracted as a geometric surface, the gastropod shell can be seen as dynamically produced by an expanding generating curve revolving around and translating along a coiling axis (Moseley, 1838; Raup, 1966). The path of the geometric center of the generating curve is the space curve parametrized by **r** : [0, 2*πn*] → ℝ^3^, *n >* 0, expressed in terms of its component functions as

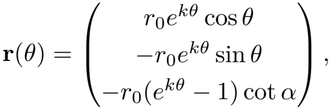

where *r*_0_, *k >* 0 and *α* ∈ (0, *π/*2].

This space curve is a conical spiral or conchospiral. It can be pictured as lying on the surface of a cone of half-angle *α* and its floor projection is a logarithmic spiral. The above equation slightly differs from the way it would be typically defined in a mathematical context. Here, the minus signs added in front of the second and third components of the position vector allow us to provide an orientation of the curve that corresponds to the one found in the biological literature when figuring gastropod shells (Cox, 1960): the shell coiling axis is placed vertically with the protoconch at the top (apex), and the last shell aperture is at the bottom and on the right in the case of dextral shells (≃ 90% of gastropods). We hereafter refer to this conventional orientation of the conchospiral or of the shell as the standard orientation. The correspondence with Raup’s model (Raup, 1966) is recovered by defining the expansion rate as *W* = *e*^2*kπ*^ and the translation rate as *T* = cot *α*.

To generate the shell surface, we assume an initial circular generating curve centered at (*r*_0_, 0, 0) and of initial radius 0 *< R*_0_ *< r*_0_ that sweeps **r**(*θ*) and exponentially expands at rate *k* as *θ* increases. The point originally located on the generating curve at (*r*_0_ + *R*_0_ cos *γ*, 0, *R*_0_ sin *γ*), with *γ* ∈ [0, 2*π*), traces out the curve parametrized by

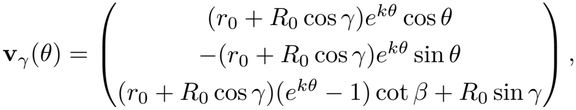

where

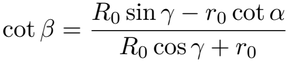

is the translation rate of the conchospiral curve traced out by **v**_*γ*_ and lying on the shell surface (Figure 1).

**Figure 1.**
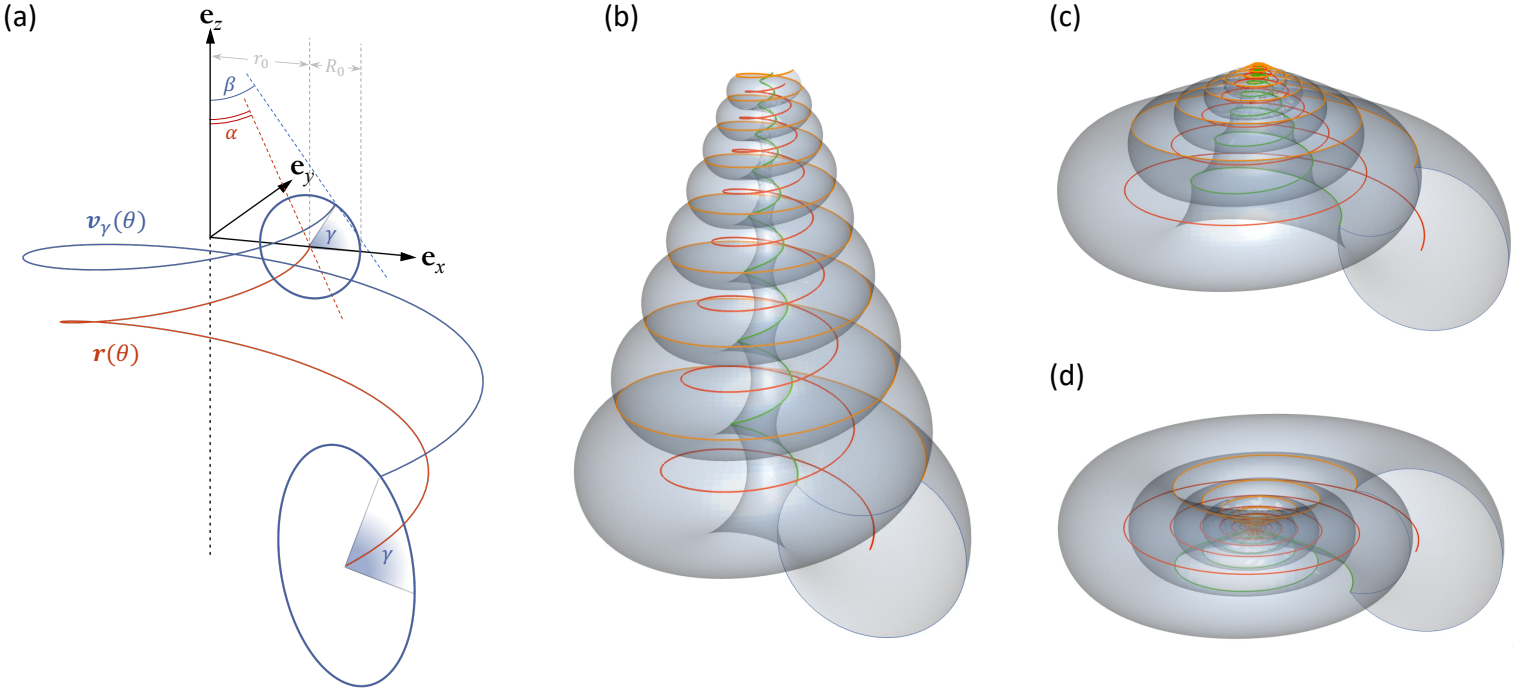
The conchospiral model. (a) The conchospirals **r**(*θ*) and **v**_*γ*_(*θ*), respectively tracing out the paths of the center of the generating curve and of one of its points. (b) Shell model generated with *R*_0_*/r*_0_ = 0.85, *k* = 0.037, *α* = *π/*15 and depiction of the central spiral (red), the umbilical suture (green) and the spiral suture (orange). (c) same with *R*_0_*/r*_0_ = 0.5, *k* = 0.7, *α* = *π/*4. (d) same with *R*_0_*/r*_0_ = 0.5, *k* = 0.7, *α* = *π/*2.

In the molluscan shell, a suture is the curve defined by the contact or intersection between successive whorls (Cox, 1960). There will be at least one such line of contact if *r*_0_, *R*_0_, *k*, and *α* are such that

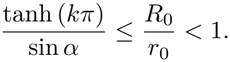

In Raup’s morphospace, this condition separating shell shapes with overlapping whorls from shell shapes with no overlap is visualized as a surface (Raup, 1967). Its expression can be derived from the above as

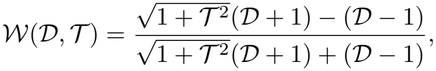

where 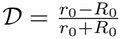 is Raup’s parameter for the relative distance of the generating curve from the coiling axis.

A suture is formed when two distinct points, located at (*r*_0_ + *R*_0_ cos *γ*, 0, *R*_0_ sin *γ*) and (*r*_0_ + *R*_0_ cos *δ*, 0, *R*_0_ sin *δ*) on the initial generating curve, yield two parametrizations **v**_*γ*_ and **v**_*δ*_ that trace out the same curve, with their parametrizations related by a 2*π*-shift. We have

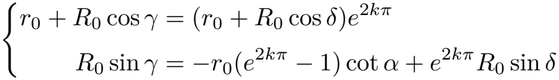

Solving this system for *δ* gives two solutions:

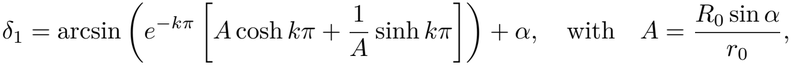

and

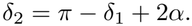

The angles *δ*_1_ and *δ*_2_ identify the points on the generating curve whose corresponding paths define the spiral suture (hereafter, suture) and the umbilical suture, respectively. The umbilical suture is not always visible in gastropods as it can be hidden by an umbilical callus. For convenience, we set *s*_0_ = *r*_0_ +*R*_0_ cos *δ*_1_ and 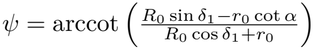. Then, after translating the coordinate system by (0, 0, *R*_0_ sin *δ*_1_)^⊤^, the suture 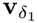 can be re-expressed as

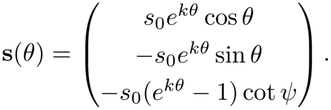

We now consider some differential properties of **s**(*θ*). Its derivative is

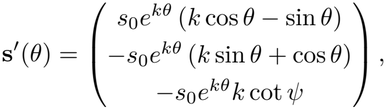

and the norm of the derivative is

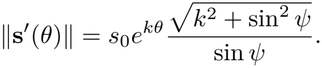

The unit tangent vector is given by

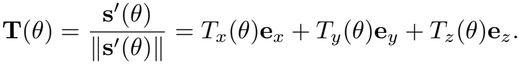

We note that the third scalar component of the unit tangent vector, *T*_*z*_(*θ*), is independent of *θ* and is thus constant for isometrically growing shells (constant *k* and *ψ*):

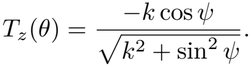

Importantly, this observation does not depend on the parametrization of the curve. Hence, it holds in the practical implementation developed in section 3, where the uniform sampling of the suture (equally-spaced digitization of points) is a discrete approximation of the arc-length parametrization.

The remaining, horizontal component of the unit tangent vector is

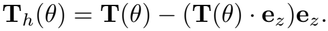

Interpreting **T**_*h*_(*θ*) as a position vector, the locus of its endpoint traces a circle of radius

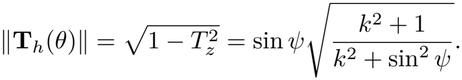

Because of the conical symmetry, the horizontal component of unit tangent vectors satisfies

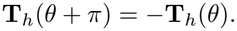

Consequently, pairs of unit tangent vectors with equal horizontal magnitudes but opposite horizontal directions (i.e., antiparallel) correspond to diametrically opposed points on this circle. By the equiangularity property of the logarithmic spiral (the floor projection of the suture), the corresponding projected position vectors **s**_*h*_(*θ*) and **s**_*h*_(*θ* + *π*) are antiparallel as well and their endpoints lie on a line passing through the spiral center.

Hence, for a conchospiral curve *S* = **s**([0, 2*πn*]) in arbitrary pose with respect to (*O*, **e**_*x*_, **e**_*y*_, **e**_*z*_), there exists a rigid motion that places the curve in standard orientation:

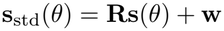

where **R** ∈ *SO*(3) is a rotation matrix and **w** ∈ ℝ^3^ is a translation vector.

These observations have useful implications for the phenotyping of gastropod shells from CT data. In most cases, a 3D model of a shell reconstructed from CT data will be in arbitrary orientation and position. From the differential geometric properties of a conchospiral-like suture digitized on the surface of the shell model, it is possible to estimate the rotation matrix and the translation vector that jointly provide the standard orientation of the suture curve. The same transformation can then be applied to the entire shell, represented by its point set *P* ⊂ ℝ ^3^, to obtain *P*_std_. From there, planar, axial sections of the shell can be obtained at any position along the digitized suture and subjected to morphometric analyses (see section 4).

### 2.3 Deviations from the conchospiral geometry

For the molluscan shell, deviations from the conchospiral geometry occur if *k* and *ψ* vary as growth proceeds, that is, if *k* and *ψ* can be expressed as functions of *θ*. Allometric change in coiling geometry is an expected phenomenon that has long been recognized and discussed in studies of the theoretical modelling of shell shape (e.g., Raup, 1967; Urdy et al., 2010). Nevertheless, even in the case of changes in *k* and *ψ* during ontogeny, their effects on the apportionment of variation among the components of the unit tangent vector should remain small. Indeed, changes in *T*_*z*_ only depend on *θ* through changes in *k* or *ψ*:

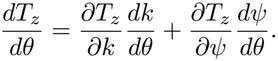

On the contrary, changes in *T*_*x*_ and *T*_*y*_ depend on *k* and *ψ* but also show an explicit, rotational dependence on *θ*:

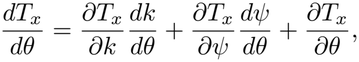

where

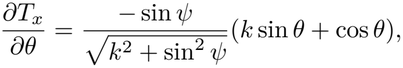

and similarly for *T*_*y*_. These dependencies induce substantial variation in the values of *T*_*x*_ and *T*_*y*_ with no equivalent contribution to *T*_*z*_. Then, if *k* and *ψ* are slowly varying functions of *θ, T*_*z*_ will not be constant, but it is still expected to be much less variable than *T*_*x*_ or *T*_*y*_:

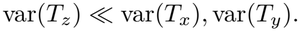

A second possible source of deviation from the conchospiral geometry arises from the compressed appearance of some gastropod shells. Members of the Bursidae family, for instance, have coiling properties resulting in shell shapes described as squashed or compressed. While the relationship to the conchospiral is obscured, the compressed geometry does not preclude the reorientation procedure described above. Indeed, the compressed suture in standard orientation, 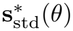, is akin to the anisotropic scaling of the conchospiral curve:

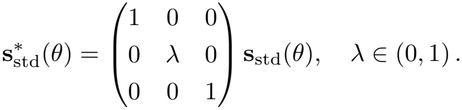

This is a linear transformation and it therefore preserves parallelism and collinearity. The antiparallelism of the projected position vectors 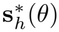 and 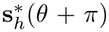 is preserved and their endpoints still lie on a line passing through the center of the ‘compressed’ logarithmic spiral.

Finally, the generating curve often substantially departs from a circular shape and many shells exhibit various kinds of spiral or radial ornamentation features. These features can make the shell surface substantially deviate from the smooth surface of the theoretical model described and illustrated above. Nevertheless, our practical experience with some ornamented taxa indicates that ornamentation and a non-circular generating curve do not preclude a satisfactory description of the suture as an approximate conchospiral curve.

In the next section, we describe a practical approach to estimating the rotation matrix and the translation vector required to place a 3D shell model in standard orientation from the digitization of its suture.

## 3 Practical implementation

Let 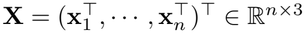 be the matrix whose rows contain the coordinates of *n* ordered points uniformly sampled along the suture of a shell from its 3D model in arbitrary orientation. We obtain the matrix of approximate unit tangent vectors 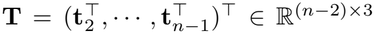 using normalized centered differences:

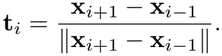

As described above, if the suture is a conchospiral or approximates its geometry, there exists a rotation of the digitized suture for which the scalar component *T*_*z*_ of the rotated unit tangent vector has negligible variance compared to that of *T*_*x*_ or *T*_*y*_. This rotation orients the suture so that its coiling axis is parallel to the *z*-axis. The optimal rotation can be obtained from the eigendecomposition

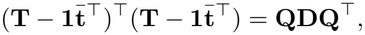

Where 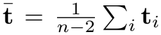, **D** is the diagonal matrix of eigenvalues (*λ*_1_ ≥ *λ*_2_ ≥ *λ*_3_), and **Q** is the matrix of column eigenvectors. After adjusting the sign of one eigenvector, if necessary, so that det(**Q**) = 1, the matrix **Q** represents the rotation providing the verticalized orientation of the suture.

The next step consists in translating the rotated suture so that its coiling axis coincides with the *z*-axis. Let **T**_*h*_ denote the ((*n* − 2) *×* 2) matrix containing the horizontal projections (i.e., the first two columns) of the rotated unit tangent vectors **TQ**:

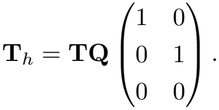

We define the matrix **X**_*h*_ similarly as the first two columns of **XQ**. Within **T**_*h*_, one can find pairs of row vectors that are exactly or approximately antiparallel. Let **t**_*h,i*_ and **t**_*h,j*_ be such a pair and let **x**_*h,i*_ = (*x*_*i*_, *y*_*i*_)^⊤^ and **x**_*h,j*_ = (*x*_*j*_, *y*_*j*_)^⊤^ be the position vectors of the corresponding points on the horizontal projection of the digitized suture. The equation of the affine line passing through these two points is of the form

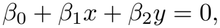

where *β*_0_ = *y*_*j*_*x*_*i*_ − *y*_*i*_*x*_*j*_, *β*_1_ = −(*y*_*j*_ − *y*_*i*_), and *β*_2_ = *x*_*j*_ − *x*_*i*_.

Let 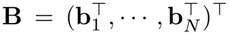 be the matrix of coefficient vectors obtained for the *N* pairs of vectors considered. It describes affine lines that should all (approximately) intersect at the point (*x*_*c*_, *y*_*c*_) corresponding to the center of the logarithmic spiral (the floor projection of the suture). Then, if we denote by 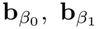, and 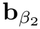 the columns of **B**, and define 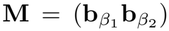, the least-square estimate of the coordinates of the spiral center is given by:

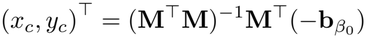

The suture in standard orientation is obtained from

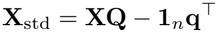

where **Q** ∈ *SO*(3) and **q** = (*x*_*c*_, *y*_*c*_, 0)^⊤^ ∈ ℝ^3^.

Let 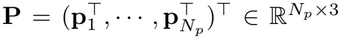 denote the matrix representation of the point set 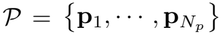 obtained from the CT scan of the shell. Then we have

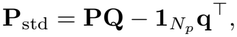

and we denote by *P*_std_ the corresponding point set. A last set of rigid motions may be applied to adjust the orientation of the shell along the *z*-axis (e.g., post-multiplying both **X**_std_ and **P**_std_ by diag(−1, 1, −1), if needed, to rotate the shell about the *y*-axis so that its apex is placed above the aperture).

From this standard orientation, axial sections of the point cloud can be obtained for any rotation **R**_*z*_(*θ*) about the *z*-axis as

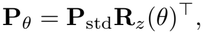

and we denote by *P*_*θ*_ the corresponding point set. The axial section at angle *θ* is then defined by

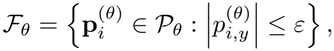

where *ε* denotes the half-thickness chosen to obtain a shell section (a slab, strictly speaking) suitable for subsequent morphometric analyses.

## 4 Examples of morphometric applications

Each axial section of the shell provides a series of whorl cross-sections at half-turn intervals along the shell coiling trajectory. A collection of such sections, obtained by varying *θ* in **R**_*z*_(*θ*), provides a dense, longitudinal sampling of the shell ontogeny, even though the outline of a whorl cross-section does not strictly correspond to the apertural shape (see Section 5). Various morphometric approaches can then be applied to this sample, depending on the shell features one wishes to characterize. Below, we use a landmarking approach for the shape analysis of both the inner and outer outlines of these successive whorl cross-sections and we illustrate some possible morphometric characterization of the gastropod shell.

Since the protocol described above can produce hundreds of cross-sections for a single individual, we suggest an automatic landmarking approach. At this stage, the points in *P* (and thus in *F*_*θ*_) are vertices of the mesh obtained from the CT scan. They are labelled according to their ordering in the STL file and these labels have no intrinsic relation to the positions of the corresponding points in ℝ^3^. We therefore first performed a relabelling of the relevant points, that is, those that lie on either the internal outline of the whorl cross-section or on its external open outline. The latter is bounded by two points *S*_*θ*_ and *S*_*θ*+2*π*_ corresponding to the position of the suture on the section, one revolution apart (Figure 2). The coordinates of these two points can be easily retrieved or estimated since the suture has been digitized manually in an ordered sequence. Their positions serve to define the region of interest for the relabelling of points.

**Figure 2.**
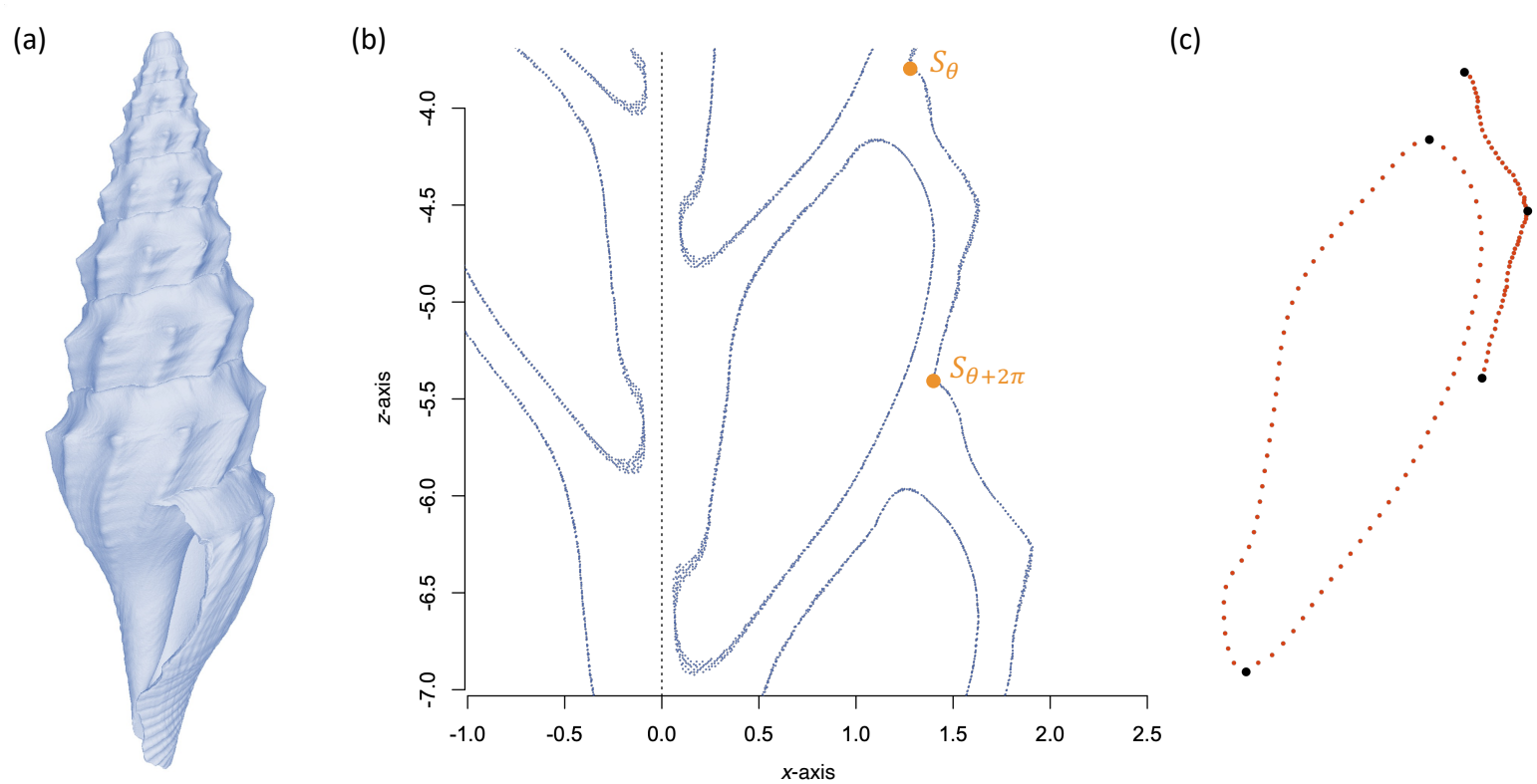
Morphometric data acquisition. (a) the 3D model of a shell in standard orientation. (b) An axial section and the position of the suture points *S*_*θ*_ and *S*_*θ*+2*π*_. (c) The configuration of landmarks (black points) and semilandmarks (red points) obtained from the resampling of the subset of *F*_*θ*_ corresponding to the inner and outer outlines of the whorl cross-section.

Using a radius-based neighborhood search (based on the function `frNN` from the R package dbscan; Hahsler et al., 2019), we found and labelled an ordered sequence of points from *S*_*θ*+2*π*_ to *S*_*θ*_ capturing the external outline of the whorl. For the internal outline, the projection of *S*_*θ*+2*π*_ onto the internal outline served as the starting point for the digitization. The R function for carrying out the standard positioning of the shell is given in the appendix (`reorient`). The functions for the neighborhood search are also provided (`Up` and `Round`), but their use requires specific parameter tuning that will depend on the quality of the scan and on the coiling geometry of the shell considered. Alternatively, it is possible to obtain these ordered sequences of labelled points with a routine converting the shell section into an image and applying image analysis tools (e.g., projection, binary rasterization, and contour detection). Depending on the resolution of the scan and on the thickness of the shell section (2*ε*), the two outlines can be made of large numbers of points and these numbers will be different from one cross-section to another and from one shell to another. We therefore used a resampling procedure (with the function `resampleCurve` from the R package Morpho; Schlager, 2025) to control for the number of points. This subset of a fixed number of relabelled points serves as landmarks and curve semi-landmarks, and their configuration captures the shape of the internal and external outline curves.

As an example, we apply the procedure to a CT scan of a Mangeliidae specimen (MNHN-IM-2007-17963; Figure 2). The suture was manually digitized in 3D Slicer (Fedorov et al., 2012), resampled to 1000 equidistant points, and exported as a CSV file. This file and the STL file were then loaded in R (version 4.4.2; R Core Team, 2024) and used as inputs to obtain the standard orientations of the suture and of the shell point set. A set of 500 axial sections were extracted from the point set and the uppermost right whorl cross-section of each section was automatically landmarked following the procedure outlined above. The 500 landmark configurations capture the ontogenetic shape changes of the whorl cross-section over three revolutions. The configurations were superimposed using generalized Procrustes analysis (Dryden & Mardia, 1998) and semi-landmarks were slid using the bending energy criterion (Gunz & Mitteroecker, 2013) with the R package `geomorph` (Adams et al., 2026). Shape space visualizations were obtained from principal component analyses of Procrustes tangent space coordinates.

Figure 3 compares two superimposition procedures. The Procrustes superimposition highlights ontogenetic changes in the shape of the inner and outer outlines. The inner outlines tend to become narrower and more elongated as growth proceeds, while the outer outline shows a progressive thinning of the shell thickness relative to whorl height. The alternative superimposition uses Bookstein shape coordinates (Bookstein, 1991). The reference points for the baseline are the projections of the highest and lowest fixed landmarks onto the coiling axis. Their coordinates are easily retrieved given the standard orientation. The advantage of this superimposition, at least for visualization purposes, is that it preserves the spatial relationship between the whorl cross-sections and their shared coiling axis, thereby retaining information about the coiled geometry of the sequence of cross-sections. In this particular case, it emphasizes that the shape changes described above occur alongside a progressive verticalization of the whorl cross-section.

**Figure 3.**
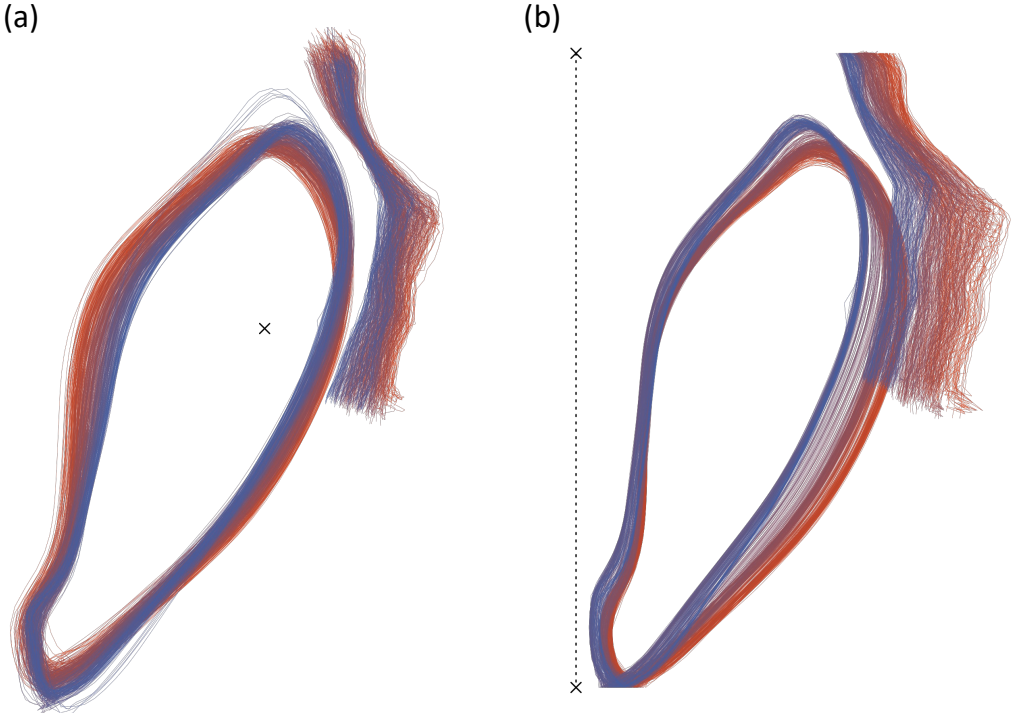
Superimposition plots. (a) Superimposition obtained from a generalized Procrustes analysis (Procrustes shape coordinates). The cross marks the position of the centroid. (b) Superimposition obtained from a baseline registration (Bookstein shape coordinates). The crosses mark the positions of the two points defining the baseline. The gradient from red to blue reflects the ontogenetic sequence from younger to older stages.

Figure 4 shows the results of a morphometric analysis based on the inner outline alone. The shape variation combines two distinct, intertwined ontogenetic patterns in the shell morphogenesis. The first pattern, corresponding to a large-scale allometric trend, is primarily reflected by shape changes along PC2 and consists in an overall relative narrowing of the cross-section in the horizontal direction (with respect to the standard orientation) during shell growth. It is congruent with the pattern documented in Figure 3. The second pattern, captured by PC1, consists of short-term oscillations in the shape of the inner outline, mostly affecting the basal part of the labrum (outer lip). This oscillatory pattern does not show any periodicity and is thus unrelated to a particular ontogenetic periodic dynamic such as the one underlying the external, axial ribbing pattern. We note that the different sliding criteria (bending energy vs. Procrustes distance) yield similar results, but represent shape variation differently. Both recover the ontogenetic trend and the short-term oscillations, but they differ in how shape variance is apportioned between them.

**Figure 4.**
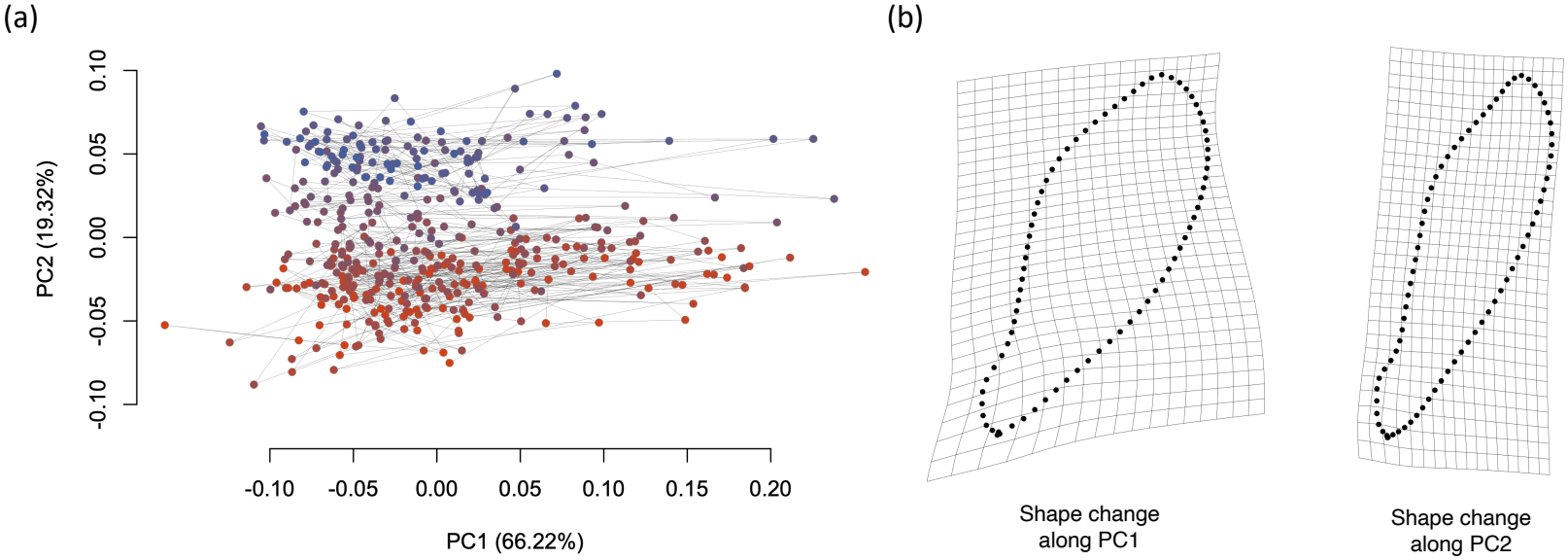
Morphometric analysis of the inner outline of the whorl cross-section. (a) Principal component of the shape tangent space. The gradient from red to blue reflects the ontogenetic sequence from younger to older stages. (b) Shape changes associated with the first and second principal components, at respectively +0.2 and +0.1 units of Procrustes distance.

Figure 5 illustrates a different approach to morphometric characterization. It shows the external surface of the shell over three revolutions, reconstructed by horizontally stacking the outer outline profiles. This depiction of the shell surface, akin to an uncoiled representation of the shell surface, could be fruitfully used to describe ornamentation, for instance by quantifying the frequency and the topography of axial ribbing patterns.

**Figure 5.**
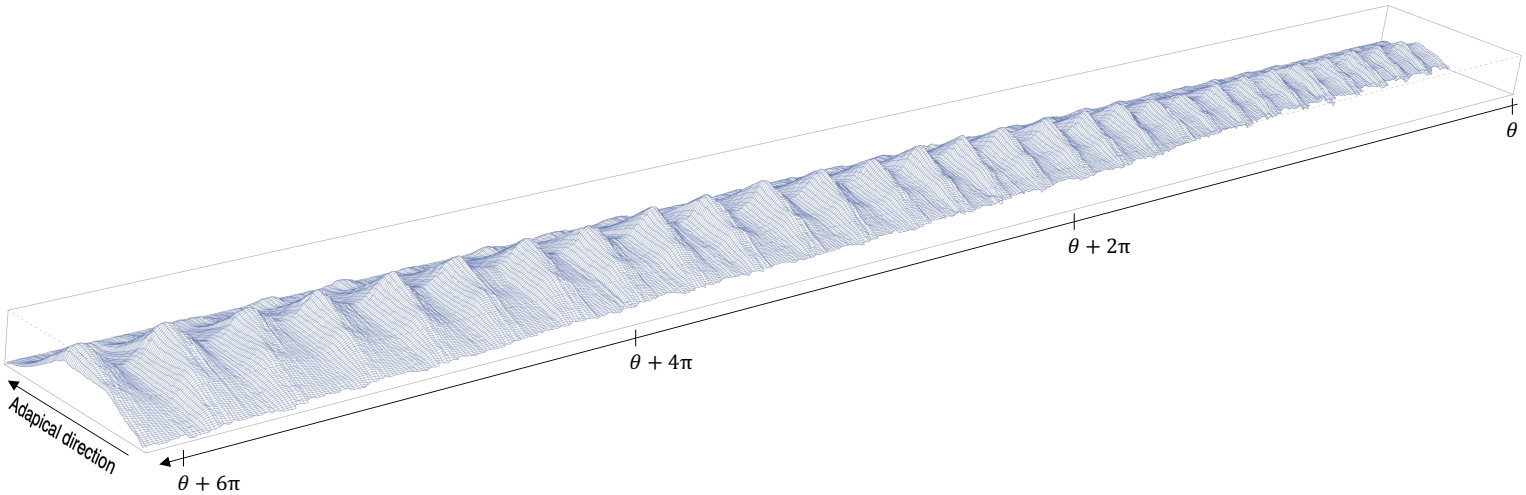
Uncoiled representation of the topography of the external surface of the whorl cross-section, reconstructed from the horizontal stacking of outer outline profiles across three revolutions.

## 5 Discussion

The protocol proposed allows the intensive and semi-automatic phenotyping of the gastropod shell. It has been shown that, if its suture exhibits or approximates the conchospiral geometry, the shell can be placed in standard orientation. From this orientation, shell sections passing through the coiling axis can be obtained, giving access to the internal and external geometry of the whorl cross-section at any position along the suture. The framework can accommodate moderate deviations from the conchospiral model, whether these deviations result from allometric variations in the rates of shell expansion and translation, or from the effects of shell ‘compression’ or ornamentation. This framework rests on the same underlying geometry as Raup’s coiling model, but exploits this geometry for the processing of CT-derived meshes and the facilitation and standardization of morphological data acquisition.

The conchospiral model (also referred to as the logarithmic spiral model in theoretical morphology) has sometimes been criticized as a framework for shell morphometrics. The model is sometimes described as implying isometric growth (e.g., Collins et al., 2021; Monnet et al., 2009; Tursch, 1997). This is not an accurate description, however, inasmuch as the model with a given parametrization does not have to be seen as a description of the entire shell. In fact, ontogenetic variation in coiling parameters can provide a basis for allometric analysis and can be easily implemented within the model (e.g., Gerber et al., 2007; Raup, 1967). In any case, this feature of the model is not problematic here, since deviations from isometry do not preclude the detection of the coiling axis.

The notion of a coiling axis has itself attracted some criticism (e.g., Ackerly, 1989; McGhee, 1999). Its presence in the model reflects the fact that the parametric representation of the conchospiral is easily expressed within a Cartesian or cylindrical coordinate system for which the *z*-axis acts as the axis of rotation. So-called “Moving reference frame” models (e.g., Ackerly, 1989; Okamoto, 1988) avoid this reliance on a coiling axis by using a local frame instead (e.g., Frenet-Serret frame). This is also the approach followed by Monnet et al. (2009), which is otherwise quite similar to ours in terms of input data (CT scan data) and purpose (morphometrics of shell ontogeny). In their approach, the detection of the centerline or curve-skeleton (the analogue of **r**(*θ*) in our approach) is obtained by the skeletonization of the shell’s interior volume and thus does not depend on a coiling axis. Nevertheless, irregularities and ornamentation of the shell inner surface (e.g., columellar folds) may introduce noise into the curve-skeleton trajectory, requiring smoothing (e.g., Noshita, 2014). In contrast, the suture is generally well-behaved (no or little smoothing needed) and relatively unaffected by ornamentation, and it is a physical feature of the shell directly observable and digitizable by the operator. Furthermore, it leads to cross-sections that are all geometrically consistent, up to their position along the suture. On the other hand, successive cross-sections obtained from a local reference frame may intersect each other depending on the local curvature and torsion of the curve-skeleton, and on the spacing and sizes of the successive cross-sections. Such intersections would lead to landmark configurations mixing up the chronology of the shell ontogeny.

The conchospiral model also provides a useful framework for studies of symmetry and asymmetry in shell shape. Most organisms have bodies or body parts that exhibit some form of symmetry. Careful morphometric studies of symmetric shapes aim to explicitly account for the symmetry group exhibited in order to decompose the total shape variation into its symmetric and asymmetric components (Gerber & Savriama, 2021). Such a decomposition is central, for instance, to morphometric studies of developmental stability and developmental integration (e.g., Klingenberg, 2008). Importantly, separating these components requires correctly identifying the symmetry group of the morphological structure, since it determines the appropriate set of transformed and relabelled copies of the underlying repeated part. In the context of gastropod morphometrics, the conchospiral model possesses a continuous similarity symmetry that relates successive whorls through a combination of screw displacement and dilation. Morphometric studies focused on the whorl cross-section can provide detailed information about local aspects of the shell morphology, but they do not capture the overarching geometry generated by the coiling process. The present framework preserves the relationship between whorl cross-sections and the global symmetry that characterizes the shell (Figure 3), while retaining the possibility of performing morphometric analyses at the whorl cross-sectional level.

A limitation of our framework is that it quantifies the size and shape of whorl cross-sections lying in planes passing through the coiling axis. While this is geometrically sound, it does not necessarily (and probably generally will not) yield cross-sections truly corresponding to peristomes (a limit shared by many morphometric schemes). One possible approach to circumvent this limitation would be to incorporate growth-line information (e.g., Doriath-Döhler et al., 2026) and, from their layout, infer one (or multiple) aperture map(s), i.e., the function(s) mapping positions on the peristome to growth rate values (e.g., Rice, 1998; Urdy et al., 2010). This would inform the parametrizations of the curves making up the shell surface: each point on a specified initial peristome would then trace out its own conchospiral curve at a rate determined by its position on the initial peristome, and the locus of all these points at a given time would trace out the non-planar outline of the peristome at that time. This, however, goes well beyond the scope of this paper.

As it stands, the current framework offers a practical protocol for handling 3D shell models that should prove helpful for addressing a wide range of questions in gastropod systematics, development, ecology, and evolution.

## Acknowledgments

We thank Maxime Varey for drawing our attention to hyperbolic functions to further simplify some mathematical expressions, Yoland Savriama for discussions about 3D models and mesh manipulation, and Zuzana Gerber for discussions about automatic outline digitization routines. Specimen MNHN-IM-2007-17963 was collected during the BOA1 cruise (doi.org/10.17600/5100060), organized by the Muséum national d’Histoire naturelle (MNHN) and the Institut de Recherche pour le Développement as part of the Tropical Deep-Sea Benthos program; we thank the cruise leader, Sarah Samadi. We also thank Barbara Buge (MNHN) for curating the specimen, and Marta Bellato and Patricia Wils (AST-RX platform, UAR 2047 DoHNEE, CNRS-MNHN, Paris) for designing the 3D-imaging protocol and reconstructing the 3D model. The 3D model was acquired through the NEO-3D project, funded by the Action Transversale du Muséum (ATM-MNHN).

## Author Contributions

Sylvain Gerber developed the phenotyping protocol, performed the morphometric analyses, and wrote the original draft of the manuscript. Paul Zaharias prepared the specimens and acquired the corresponding shell CT scans. Isabelle Allexandre digitized the suture of the specimen used in the figures. All authors read and approved the final manuscript.

## Appendix

The accompanying R functions are provided to facilitate the implementation of the procedures described here. The function reorient places a shell in standard orientation from its digitized suture. The functions Up and Round implement point-sequence reconstruction algorithms for the outer and inner outlines, respectively, based on local neighbourhood searches. These functions are intended for use with point clouds satisfying the geometric assumptions described above and may need parameter and threshold adjustments when applied to different datasets.

~~~
reorient <- function (X, P) { # X is the (n *3) matrix of coordinates of the
    digitized suture , P is the (N *3) matrix of coordinates of the mesh vertices
        n <- nrow (X)
        N <- nrow (P)
        t <- X [3: n ,] - X [1:(n -2) ,]
        normt <- sqrt (apply (t^2 , 1 , sum))
        T <- diag (1/ normt) %*% t
        # Rigid motions Q and q
        Q <- eigen (cov (T)) $vectors
        if (det (Q) <0) Q[,3] <- -Q[,3]
        Th <- (T %*% Q) [,1:2]
        XQ <- X %*% Q
        B <- c()
        for (i in 1:(n -2)) {
                 d <- apply ((matrix (Th[i ,] ,(n -2) ,2 , byrow =T)- Th) ^2 ,1 , sum)
                 j <- which (d== max (d)) [1]
                 B <- rbind (B, c(XQ[j +1 ,2]* XQ[i+1 ,1] - XQ[i +1 ,2]* XQ[j+1 ,1] , -(XQ[j+1 ,2] - XQ[
i +1 ,2]) , XQ[j+1 ,1] - XQ[i +1 ,1]))
                 }
        M <- B [,2:3]
        xcyc <- solve (t(M) %*% M) %*% t(M) %*% matrix (- B[,1] ,(n -2) ,1)
        q <- c(xcyc ,0)
        Xstd <- X %*% Q - matrix (q,n ,3 , byrow =T)
        # Final adjustments (first point of the digitized suture at z=0 , last point at the bottom right)
        flip <- diag (3)
        if (Xstd [1 ,3] < Xstd [n ,3]) flip <- diag (c(-1 ,1 , -1))
        Xstd <- Xstd %*% flip
        shift <- c(0 ,0 , Xstd [1 ,3])
        Xstd <- Xstd - matrix (shift ,n ,3 , byrow =T)
        ang <- acos (Xstd [n ,1]/ sqrt (sum (Xstd [n , 1: 2] ^2)))
        if (Xstd [n ,2] >0) ang <- - ang
        rot <- matrix (c(cos (ang) ,- sin (ang) ,0 , sin (ang), cos (ang) ,0 ,0 ,0 ,1) ,3 ,3)
        Xstd <- Xstd %*% rot
        Pstd <- ((P %*% Q - matrix (q,N ,3 , byrow =T)) %*% flip - matrix (shift ,N ,3 , byrow =T)) %*% rot
        list (Xstd =Xstd , Pstd = Pstd)
}
Up <- function (point . set , start . pt , end . pt , threshold) {
                 point . seq <- c()
                 x <- start . pt
                 done <- FALSE
                 cloud <- point . set [- c(which (point . set [,2] < start . pt [2])) ,]
                 while (done == FALSE) {
                           subset . id <- frNN (cloud , eps = threshold , query = matrix (x, nrow = 1)) $id
             [[1]]
if (length (subset . id) ==0) subset . id <- frNN (cloud , eps =1.5* threshold , query = matrix (x, nrow = 1)) $id [[1]]
                           x <- cloud [subset . id[length (subset . id)],]
                           point . seq <- rbind (point . seq , cloud [subset . id ,])
                           cloud <- cloud [- subset . id ,]
                           if (dist (rbind (x, end . pt)) <threshold) done <- TRUE
                           }
                 list (point . seq = rbind (point . seq , end . pt))
}
Round <- function (point . set , start . pt , threshold) {
             x <- start . pt
             done <- FALSE
             cloud <- point . set
             subset . id <- frNN (cloud , eps = threshold , query = matrix (x, nrow = 1)) $id [[1]]
             above <- which (cloud [subset . id ,2] >=x [2])
             point . seq <- cloud [subset . id[above ],]
             x <- cloud [subset . id[above [length (above)]] ,]
             cloud <- point . set [- subset . id ,]
             while (done == FALSE) {
                       subset . id <- frNN (cloud , eps = threshold , query = matrix (x, nrow = 1)) $id
   [[1]]
                       if (length (subset . id) ==0) subset . id <- frNN (cloud , eps =1.5* threshold ,
query = matrix (x, nrow = 1)) $id [[1]]
                       x <- cloud [subset . id[length (subset . id)],]
                       point . seq <- rbind (point . seq , cloud [subset . id ,])
                       cloud <- cloud [- subset . id ,]
                       if (nrow (cloud) ==0) done <- TRUE
                       }
     list (point . seq = point . seq)
}
~~~

## Footnotes

1 This paper only considers the quantitative characterization of shell shape using 2D morphometrics. In the case of 3D morphometrics of shells, the orientation problem is replaced by the challenge of defining a superimposition procedure that appropriately accounts for the coiling geometry.

